# *hsrω* lncRNA modulates humoral immunity in *Drosophila melanogaster* fat body via multiple signalling pathways

**DOI:** 10.64898/2026.12.27.777041

**Authors:** Anjali Muraleedharan, Subhash C Lakhotia

## Abstract

The *hsrω* is a developmentally active and cell stress inducible gene in *Drosophila melanogaster* that produces multiple long non-coding RNAs with a major role in organization of omega speckles that regulate dynamics of hnRNPs and some other RBPs. Following our laboratory’s earlier observation that downregulation of *hsrω* transcripts affects expression of many genes including the immune response pathway genes, we examined relation between *hsrω* and humoral immune response in *Drosophila* using targeted down- or up-regulation of *hsrω* transcripts. *Act-Gal4* or *cg-*Gal4 driven down- or up-regulation of *hsrω* resulted in significant decrease or increase in transcripts of antimicrobial peptides (AMPs) like Cecropin, Attacin, Diptericin and Drosomycin in whole larvae or in fat body, respectively. To understand the basis of such changes, we examined cellular distribution and levels of some of the key regulators in the different humoral immune signalling pathways in larval fat body, the major source of AMPs. Downregulation of *hsrω* resulted in significant decrease in levels of nuclear as well as cytoplasmic Relish, pJNK, and p38, and a decrease in nuclear levels of Tak1, while overexpression of *hsrω* was associated with significant increase of both cytoplasmic and nuclear Tak1, Relish, pJNK and p38 and cytoplasmic dFOXO; the nuclear dFOXO levels remained unchanged in either condition. Our study shows for the first time that the *hsrω* lncRNA gene positively regulates innate immunity in *Drosophila melanogaster* via multiple signalling pathways, and thus expands the diversity of regulatory roles of this non-coding gene to *Drosophila* innate immunity as well.

## 1. Introduction

The immune system of *Drosophila* is constantly challenged by various micro-organisms due to exposure to viruses, bacteria, fungi etc present in its normal habitat of fermenting food sources. Flies, like other insects, rely on cellular and humoral innate immune responses to combat such infections [1, 2]. The cellular response in insects is mediated by changes in the production and behaviour of different blood cells or hemocytes produced by the lymph gland [3, 4]. The humoral response, regulated by multiple signalling pathways like Imd, Toll, JNK, JAK/STAT etc, involves production of immune effector antimicrobial peptides or AMPs [2, 5-7].

The *hsrω* gene of *Drosophila melanogaster* is developmentally expressed in almost all cell types and is cell stress-inducible [8]. It produces multiple long non-coding RNAs (lncRNAs) of which the longer nuclear transcripts organize the nucleoplasmic omega speckles to regulate intra-cellular dynamics of diverse hnRNPs and some other RNA-binding proteins; consequently, the *hsrω* gene affects multiple cell-physiological processes during development and cell-stress shock response [8-12].

An earlier study from our lab [9] showed that downregulation of *hsrω* suppresses JNK activation, which is one the signalling pathways involved in humoral immune response [2, 6]. Another study from our lab [13] noted that following down-regulation of the *hsrω* lncRNAs, expression of many genes including those associated with stress response, cell and tissue death pathways, autophagy, toll signalling, innate immune pathways etc was also significantly affected.

In view of the above, we undertook the present study to understand connection between the *hsrω* gene activity and innate immunity in *D. melanogaster*. We down- or up-regulated *hsrω* in larval fat bodies, one of the major immune organs for production of AMPs in *Drosophila* [6, 14], and checked expression of different AMPs, and changes in levels of some of the major regulators of the innate immunity response. Our results show for the first time that *hsrω* transcripts positively regulate innate immunity by modulating sub-cellular distribution and levels of some of the important regulatory members of multiple immune signalling pathways.

## 2. Materials and Methods

### 2.1. Fly stocks and rearing of *Drosophila*

All fly stocks were maintained and the desired crosses set at 24±1°C on standard food with agar, maize powder, yeast, and sugar. The following fly stocks were used: *Oregon R* (wild type, *y*^*1*^ *w*; Act5C-Gal4/CyO* (BDSC 8807), *w*^*1118*^; *cg-Gal4* (BDSC 7011), *w*; EP93D/EP93D* [9], and *w\**; *pUHEX2A-RNAi* [15]; these four genotypes are referred to here as *Act-Gal4, cg-Gal4, EP93D* and *exon-RNAi*, respectively.

### 2.2. RNA Isolation and RT PCR

Total RNAs were isolated from 5-6 healthy wandering 90 hr old (after hatching) third instar larvae or from fat bodies of 50 larvae of the desired genotype using the TRIZOL reagent (Sigma-Aldrich, Cat#T9424) as described earlier [16]. The RNA pellet was dissolved in 15μL Diethyl Pyrocarbonate (DEPC) treated water and quantified with Nanodrop. lμg RNA was treated with 1U RNAse free DNAse1 (Thermo Fisher Scientific, Cat# 89836) at 37°C for 20 min before first strand cDNA synthesis using 200U/μl reverse transcriptase and random hexamer primers (Thermo Fischer scientific). Real Time PCR (qRT-PCR) for quantifying specific transcripts was carried out using 2 picomol/μl of the desired primer sets for different *hsrω* and AMP transcripts (see Table S1 in Supplementary Material) in 5μl GeneSure Sybr Green/ROX qPCR Master Mix (Genetix, Cat# PGK022-A) in a final volume of 10 μl using the ABI 7500 Real time PCR system. All qRT-PCRs were carried out in 2-3 biological replicates with three technical replicates for each genotype. Levels of RP49 transcripts were used as internal control in all cases. The fold change was calculated using the double delta ct values [17]. Statistical analysis was performed by a 2-tailed unpaired t-test between log2 fold changes in the two compared sets. The level of significance is shown as * for p ≤ 0.05, ** for p ≤ 0.01, *** for p ≤ 0.001, and **** for p ≤ 0.0001 and ‘ns’ for non-significant difference in the graphs.

### 2.3. Immunostaining

Fat bodies from 90 hr old (after hatching) larvae of the 4 genotypes (undriven *exon-RNAi* and *EP93D* (control) and *cg-Gal4* driven *exon-RNAi* and *EP93D* (experimental) were processed together for immuno-staining for each of the target proteins (Tak1, Relish, pJNK, dFOXO and p38) as described earlier [18]. Briefly, the fat bodies, dissected out in 1X PBS (37mM NaCl, 2.7mM KCl, 10mM Na_2_HPO_4_ and 1.8mM KH_2_PO_4_, pH 7.4), were fixed with freshly prepared 4% PFA for 30 minutes, washed 3X (15 min each) with 0.1% PBST (1X PBS with 0.1% Triton X), blocked in blocking solution (1× PBS, 0.1% Triton-X, 0.1% BSA, 10% FCS, and 0.02% Thiomersal) for 2 hr, and incubated overnight with the desired primary antibody at 4^0^C. After washing and re-blocking, the fat bodies were incubated in the desired secondary antibody for 2 hr at 24°C followed by washing in 0.1% PBST. The tissues were counterstained with DAPI (4′,6-Diamidino-2-Phenylindole, Dihydrochloride, Thermo-Fisher Scientific, Cat# D1306, 1 μg/ml), mounted in DABCO (1,4-Diazabicyclooctane, Sigma, Cat# D27802) and imaged using the Zeiss Meta 510 confocal or Zeiss Apotome 3 microscope using 40X Plan-Neofluor oil (NA 1.3) objective. The following primary antibodies were used: (1) Anti-Tak1 (phospho Thr171) Rabbit polyclonal antibody (GeneTex, 1:100), (2) Anti-Relish-C 21F3 Mouse monoclonal antibody (DSHB, 1:50), (3) Anti-Phospho-SAPK/JNK (Thr 183/Tyr 185) Rabbit monoclonal antibody (Cell Signalling Technology, Cat No: 4668, 1:100), (4) Anti-Forkhead box protein O/dFOXO rabbit polyclonal antibody (Abcam, Cat No: ab195977, 1:100), and (5) Anti-Phospho-p38 MAPK-T180/Y182 Rabbit mAb (Sigma, 1:100). The following secondary antibodies (Iinvitrogen) were used: (1) Goat anti-mouse Alexa-Flour 546 (1:200), (2) Donkey anti-rabbit Alexa-Flour 546(1:200).

### 2.4. Image analysis and quantification

Each immunostaining was carried out in two independent biological replicates. Fat body from at least 5 larvae of the given genotype were examined in each replicate. Immunostaining intensities were quantified using the Fiji/ImageJ. Projection images of the middle 10 optical sections per Z-stack of the immunostained larval fat body were used for measurement of signal intensity for a given protein in cytoplasm: signal intensities in three randomly identified squares (500 μm^2^) in cytoplasmic region per fat body projection image were averaged for each set of immunostaining. For quantifying nuclear levels of the given protein, five nuclei in one middle optical section of each fat body preparation were outlined using the free hand tool, the signal intensity in each of these ROIs measured, and averaged. For eSRRF analysis [19], middle region of each immunostained fat body was chosen and 15 timelapse (1 sec) images were collected using the Apotome 3. The images were processed using the eSRRF plugin in Fiji/ImageJ for measuring the cytoplasmic and nuclear signal intensities as above.

The measured fluorescence intensities were plotted using the Graph-Pad Prism 8.4.2. Statistical analysis was performed by a 2-tailed unpaired t-test using the mean intensities in the 2 compared groups. The level of significance is shown as * for p ≤ 0.05, ** for p ≤ 0.01, *** for p ≤ 0.001, and **** for p ≤ 0.0001 and ‘ns’ for non-significant difference in the graphs.

### 2.5 Bacterial infection

Following overnight culture in Luria Broth (LB) at 37^0^C in a shaker incubator, *E*.*coli* (DH-5α) cells were collected and diluted with LB to an Optical density of 0.1 as described [20]. Young flies (2-3 days old) of the desired genotypes were pricked with a sterile needle dipped either in bacteria-containing or only LB (control) solution. The pricked individuals were monitored for the next two hr for any lethality, and any fly that died during this period was discarded. The surviving flies were monitored after 24 hr of infection for lethality or any other phenotype.

### 2.6 Climbing assay

Flies of different genotypes were assayed for their limbing ability 48 hr after infection with 20 flies in each biological replicate (total flies = 40 for each genotype) following the standard procedure [21]. Uninfected flies of same age were used as control. Flies that failed to climb a distance of 7cm in 10 sec were considered to have locomotory defect. Statistical analysis was performed by a 2-tailed unpaired t-test between the means of % flies that climbed the 7cm distance in 10 sec in the 2 compared groups. The level of significance is shown as * for p ≤ 0.05, ** for p ≤ 0.01, *** for p ≤ 0.001, and **** for p ≤ 0.0001 and ‘ns’ for non-significant difference in the graphs.

## 3. Results

To understand functional significance of *hsrω* transcripts in the immune response, we downregulated levels of *hsrω* transcripts using a Gal4-responsive *exon-RNA* transgene, which targets the exon 2 of *hsrω* [15]. The exon 2 being common to all the *hsrω* transcripts, the *exon-RNAi* transgene expression is expected to down-regulate all transcripts of this gene. The *hsrω* transcripts were upregulated by over-expression of a Gal4-responsive *hsrω* allele, the *EP93D* [9]. The expected down- or over-expression of *hsrω* transcripts was confirmed by driving expression of the *exon-RNAi* transgene or the *EP93D* allele, respectively, with the fat body specific *cg-Gal4* driver [22] and quantification of *hsrω* transcripts in 90 hr old (after hatching) third instar larval fat bodies through qRT-PCR using *hsrω-RD, hsrω-exon 1* or *hsrω-repeat* specific primer pairs (Table S1 in Supplementary Material). It is noted that *exon 1*-specific primer pair amplifies all the 7 *hsrω* transcripts while the *repeat* specific primers amplify all the longer nucleus-limited *hsrω* transcripts that carry the 280bp tandem repeats [15]. The *hsrω-RD* specific primers amplify only the *RD* transcript which includes a part of the proximal *hsrω* promoter region. Since the *EP93D* carries insertion of an *EP* element within this region of promoter [9], the *EP93D/+* individuals have only one functional copy of this region of the gene. However, in agreement with the earlier reported dosage compensation at this gene locus [23], the RD transcript levels in undriven *EP93D* and *cg-Gal4>EP93D* (with only one copy of the RD transcript encoding region) were comparable to that in undriven *exon-RNAi* (with two copies of wild type *hsrω* alleles). As expected, levels of all the *hsrω* transcript amplicons produced by the exon-specific as well as the repeat-specific primer pairs were significantly reduced and elevated in *cg-Gal4>exon-RNAi* and *cg-Gal4>EP93D* fat bodies, respectively (see Supplementary Fig. S1).

### 3.1. *Act-Gal4* or *cg-Gal4* driven changes in *hsrω* transcripts affect AMP levels globally or in fat body, respectively

We assayed levels of four *Drosophila* AMPs, of which the Cecropin, Attacin and Diptericin are regulated primarily by the IMD pathway and the Drosomycin is regulated by Toll, IMD, JNK and JAK/STAT pathways [6, 24]. Using *Act-Gal4*, a global Gal4 driver [9], to drive *exon-RNAi* or *EP93D*, we quantified expression of these AMP genes in whole larval body through qRT-PCR. Expression of all the four AMPs was significantly downregulated in *Act-Gal4>exon-RNAi* expressing larvae (Fig. 1A) but substantially upregulated when the *hsrω* was overexpressed in *Act-Gal4>EP93D* (Fig 1B). In parallel with the above whole-body results, the *cg-Gal4>exon-RNAi* or cg*-Gal4>EP93D* larval fat bodies also displayed reduced or elevated expression, respectively, of all the 4 examined AMPs (Fig. 1C, D). Notably, levels of Drosomycin transcripts were maximally affected in whole body as well as in fat body (Fig. 1).

**Fig. 1.**
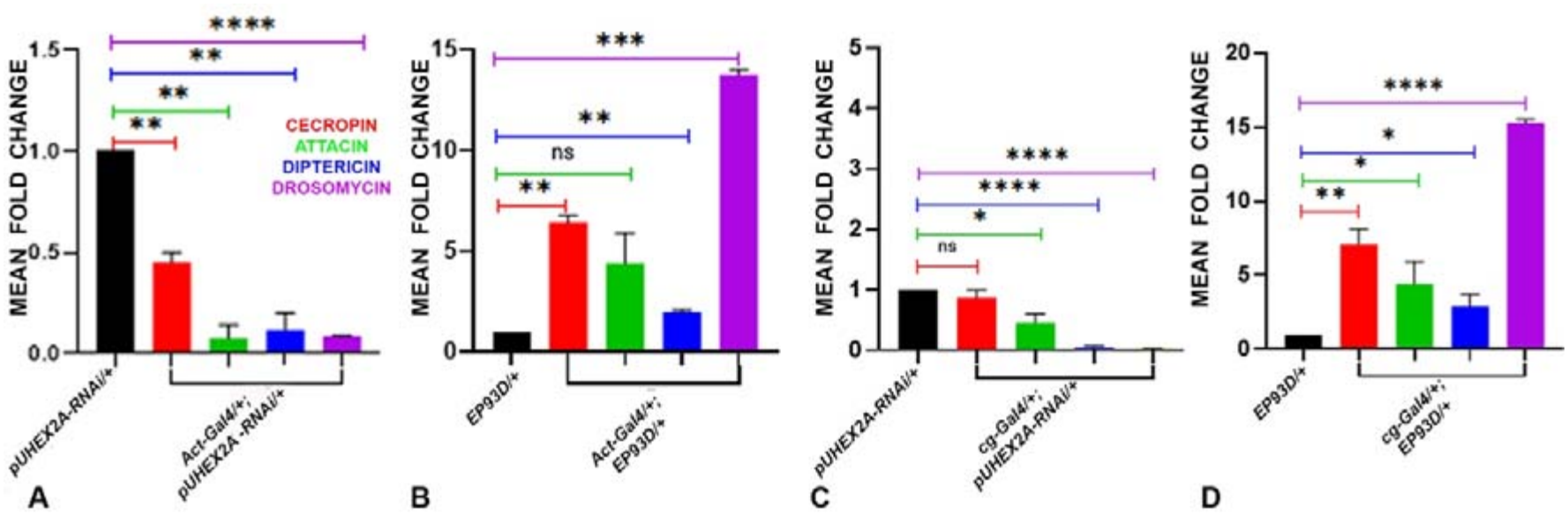
*hsrω* transcripts and AMP levels are positively correlated. **A-B.** AMP transcript levels (Y-axis) in whole larvae of different genotypes (X-axis) following *Act-Gal4* driven global down- (**A)** or up-regulation (**B)** of *hsrω* transcripts. **C-D**. Changes in AMP transcript levels (Y-axis) in fat bodies of different genotypes (X-axis) following *cg-Gal4* driven down- (**C)** or up-regulation (**D)** of *hsrω* transcripts; color codes for different AMPs given in **A**. Levels of each AMP transcripts in *exon-RNAi/+* or in *EP93D/+* whole larvae or fat bodies were taken as 1.

Together, these results indicate a positive regulation of AMPs by *hsrω* transcripts.

### 3.2. Modulation of *hsrω* transcripts affects nuclear levels of Tak1, Relish, p-JNK and p38 but not dFOXO in larval fat body

In view of the results in section 3.1, we examined effects of modulated *hsrω* transcript levels on abundance of Tak1, Relish, pJNK, dFOXO, and p38, the key effectors regulating AMP synthesis via different signalling pathways in fat body [6, 14].

Tak1 is a core kinase of the IMD and JNK pathways whose downstream signalling activates Relish and JNK [6, 25]. Immunostaining of control fat bodies and of those with altered *hsrω* transcript levels revealed that downregulation of *hsrω* (*cg-Gal4>exon-RNAi*) was associated with a significant decrease in nuclear Tak1 without any appreciable change in its cytoplasmic levels (Fig. 2A-B’, E, F). Upregulation of *hsrω* transcripts in fat body (*cg-Gal4>EP93D*) significantly elevated nuclear as well as cytoplasmic levels of Tak1 (Fig. 2C-D’, E, F). These results indicate a link between *hsrω* transcript levels and spatial distribution and abundance of one of the major upstream kinases in the IMD and JNK pathways.

**Figure 2.**
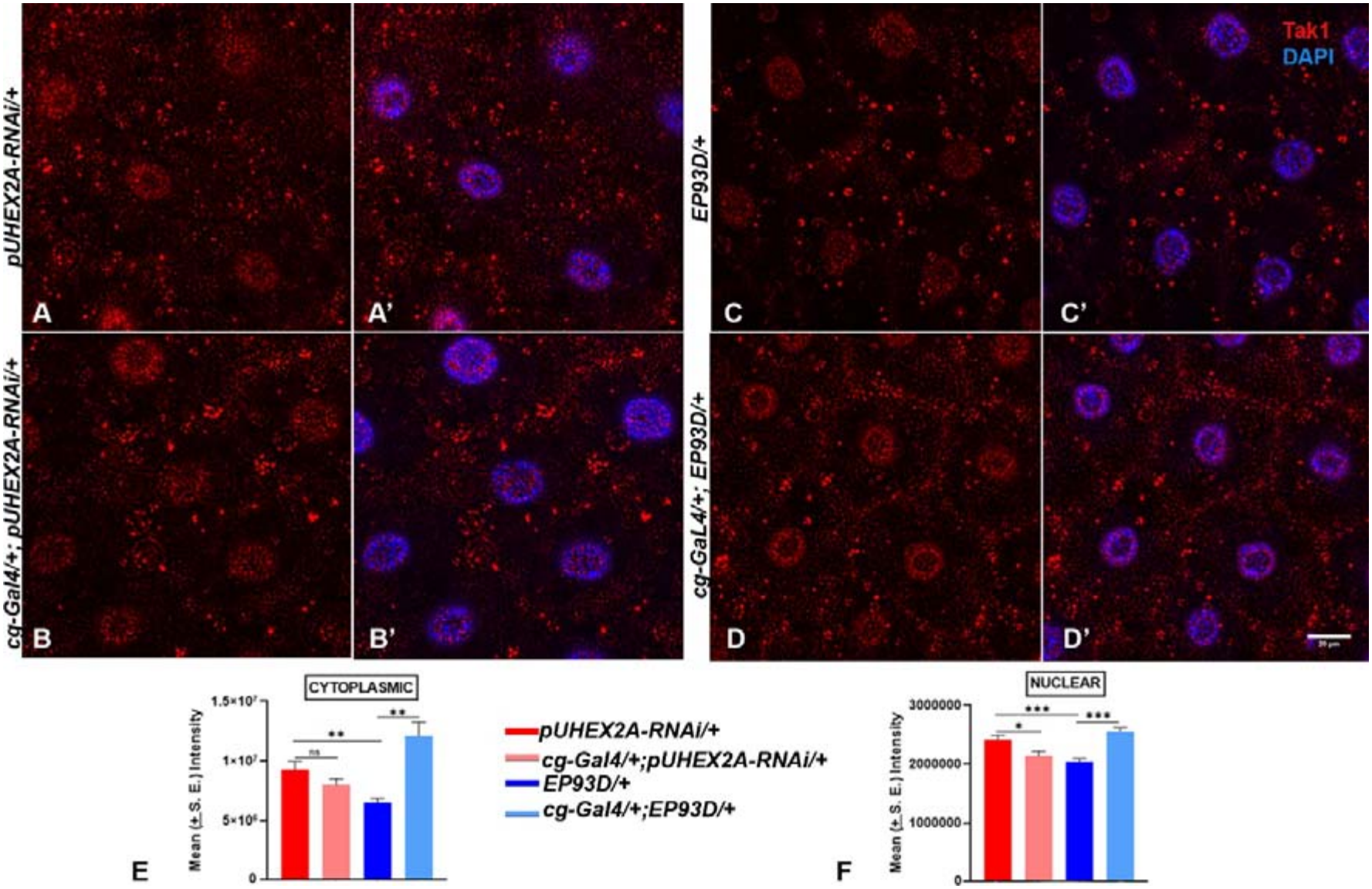
Tak1 levels in fat body cells change in proportion to the levels of *hsrω* transcripts. **A-D’.** eSRRF processed images of larval fat bodies of different genotypes (noted on left of each row) showing levels of Tak1 (red). Scale bar in D’ represents 20μm and applies to all panels. **E-F** Histograms showing mean cytoplasmic (**E**) and nuclear (**F**) Tak1 signal intensities (Y-axis) in different genotypes (X-axis); color codes for genotypes shown between **E** and **F**.

Next, we checked levels of the Relish transcription factor, a canonical IMD pathway effector. Following Tak1 activation, Relish gets cleaved and translocates to nucleus to activate AMP genes like *Cecropin, Attacin, Diptericin* and, to a small extent, *Drosomycin* [6, 24, 26]. In agreement with the above noted changes in Tak1 levels, down-regulation of *hsrω* in fat body reduced levels of both cytoplasmic and nuclear Relish compared to control (Fig. 3A-B’, E and F) while *hsrω* overexpression led to a significant increase in Relish levels in cytoplasm as well as nucleus (Fig. 3C-D’, E and F).

**Figure 3.**
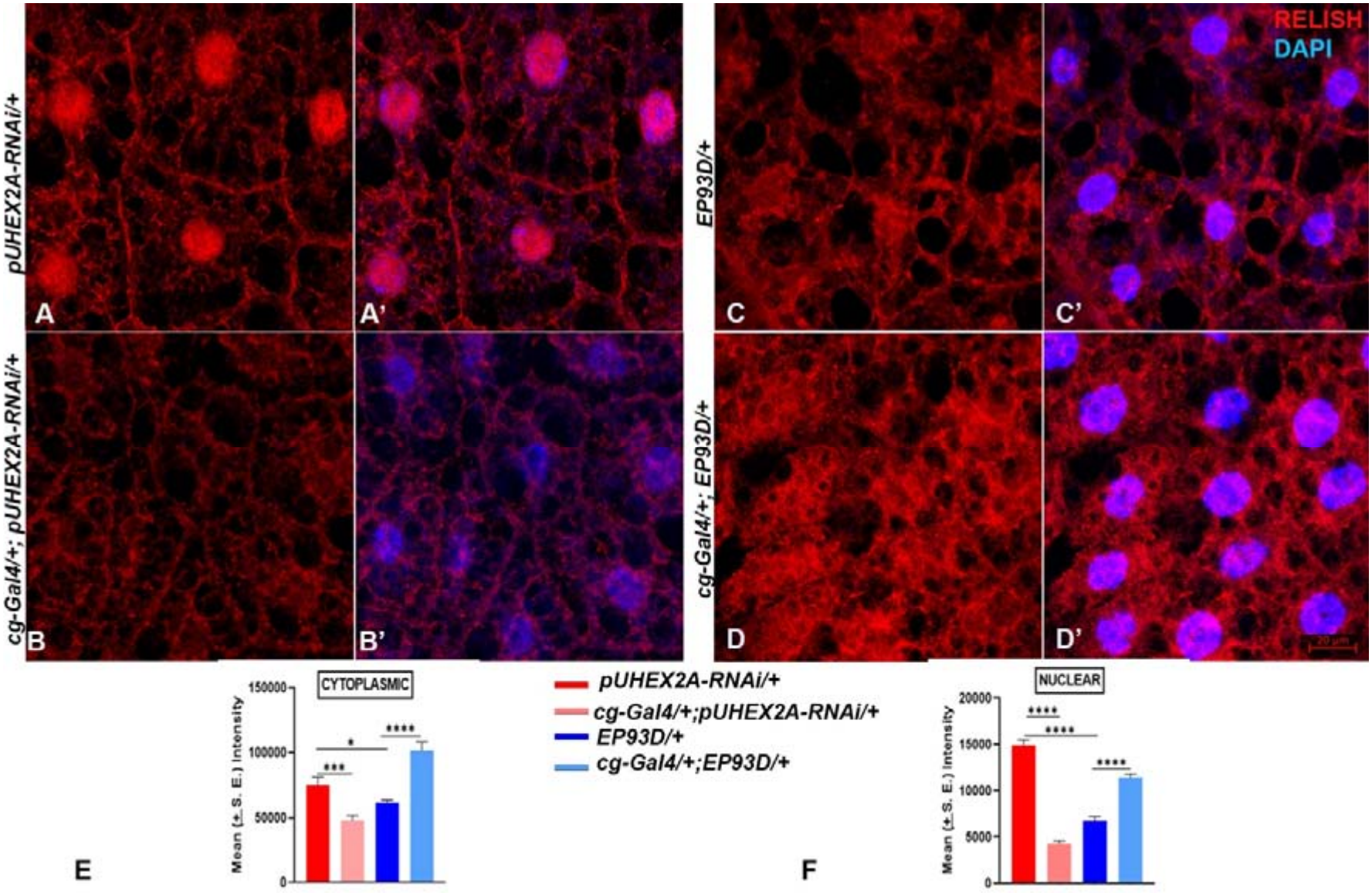
Relish levels in fat body cells change in proportion to the levels of *hsrω* transcripts. **A-D’.** Confocal projection images of Fat bodies immunostained for Relish. Genotypes are noted on left of each row. Scale bar in D’ represents 20μm and applies to all panels. **E-F** Histograms showing mean cytoplasmic (**E**) and nuclear (**F**) Relish signal intensities (Y-axis) in different genotypes (X-axis); color codes for genotypes shown between **E** and **F**.

In addition to activating AMP expression via the Relish transcription factor, Tak1 also regulates AMP expression by activating the JNK pathway [2, 6, 27]. Phosphorylation of JNK activates AMP expression via two pathways: firstly, it promotes nuclear translocation of dFOXO and AP1 transcription factors each of which induce expression of AMPs [28] and secondly, as part of the JAK-STAT pathway, pJNK, in association with p38, leads to activation of the UPD cytokine [27, 29], which signals expression of *Drosomycin* [2].

We found that *hsrω* downregulation was associated with a significant decrease in the levels of both cytoplasmic and nuclear levels of JNK, with the nuclear pJNK being nearly absent in *cg-Gal4>exon-RNAi* fat bodies (Fig. 4A-B’, E and F). On the other hand, the cytoplasmic as well as nuclear pJNK levels were significantly upregulated in the fat bodies of *cg-Gal4>EP93D* compared to the undriven controls (Fig. 4C-D’, E and F).

**Figure 4.**
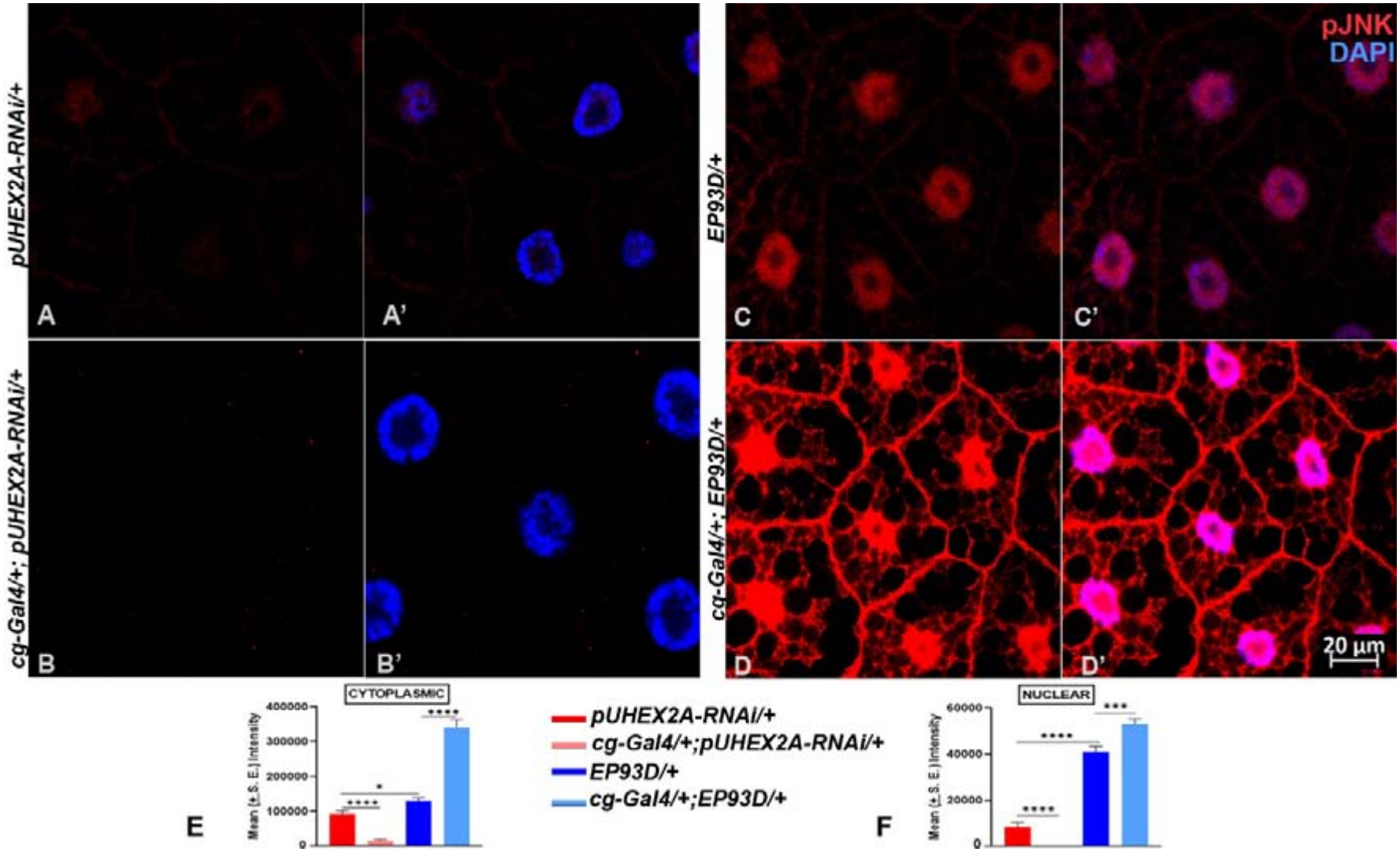
pJNK levels in fat body cells change in proportion to the levels of *hsrω* transcripts. **A-D’.** Confocal projection images of Fat body immunostained for pJNK. Genotypes are noted on left of each row. Scale bar in D’ represents 20μm and applies to all images. **E-F** Histograms showing mean cytoplasmic (**E**) and nuclear (**F**) pJNK signal intensities (Y-axis) in different genotypes (X-axis); color codes for genotypes shown between **E** and **F**.

We next checked expression of dFOXO transcription factor, which following activation by JNK translocates to the nucleus and induces expression of multiple genes including AMPs [28, 30]. We found that neither the down- nor up-regulation of *hsrω* affected nuclear levels of dFOXO when compared with respective controls. The cytoplasmic dFOXO levels in fat bodies with reduced *hsrω* transcripts remained similar to the control (Fig. 5A-B’) but were higher when *hsrω* transcripts were elevated (Fig. 5C-D’). Interestingly, cytoplasmic as well as nuclear levels of dFOXO in undriven *EP93D/+* fat body cells were detectably higher than in undriven or *cg-Gal4>exon-RNAi* fat bodies (Fig. 5E-F).

**Figure 5.**
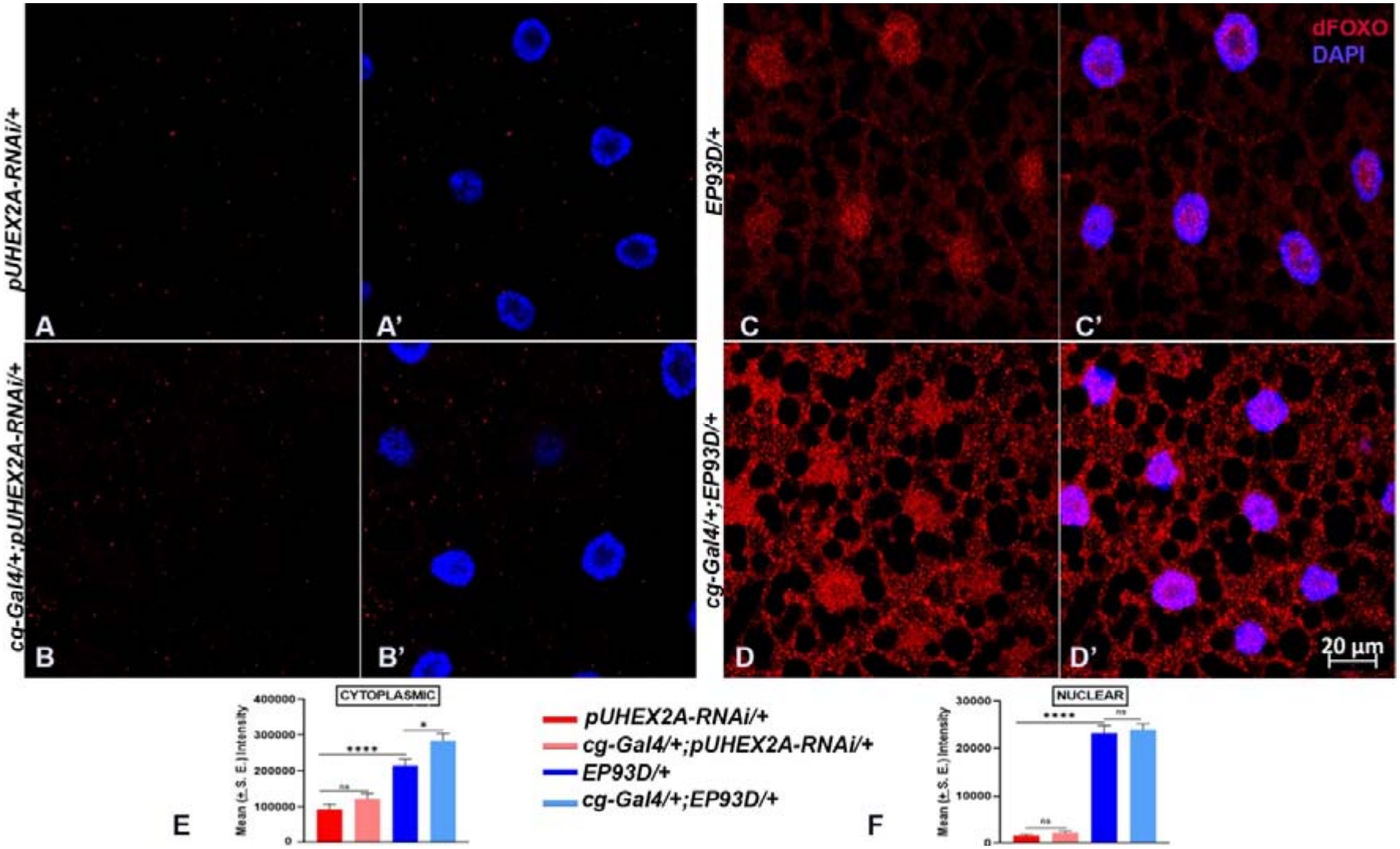
dFOXO levels in fat body cells not much affected by levels of *hsrω* transcripts. **A-D’.** Confocal projection images of Fat body immunostained for dFOXO. Genotypes are noted on left of each column. Scale bar in D’ represents 20μm and applies to all images. **E-F** Histograms showing mean cytoplasmic (**E**) and nuclear (**F**) dFOXO signal intensities (Y-axis) in different genotypes (X-axis); color codes for genotypes shown between **E** and **F**.

As noted above, the p38 protein links JNK with the JAK/STAT pathway via UPD. Immunostaining of larval fat bodies for p38 revealed a distinct down-regulation of p38 in cytoplasm as well as nucleus when *hsrω* was downregulated (Fig. 6A-B’, E and F) but a significantly up-regulated in both cytoplasm and nucleus following over-expression of *hsrω* (Fig. 6C-D’, E and F).

**Figure 6.**
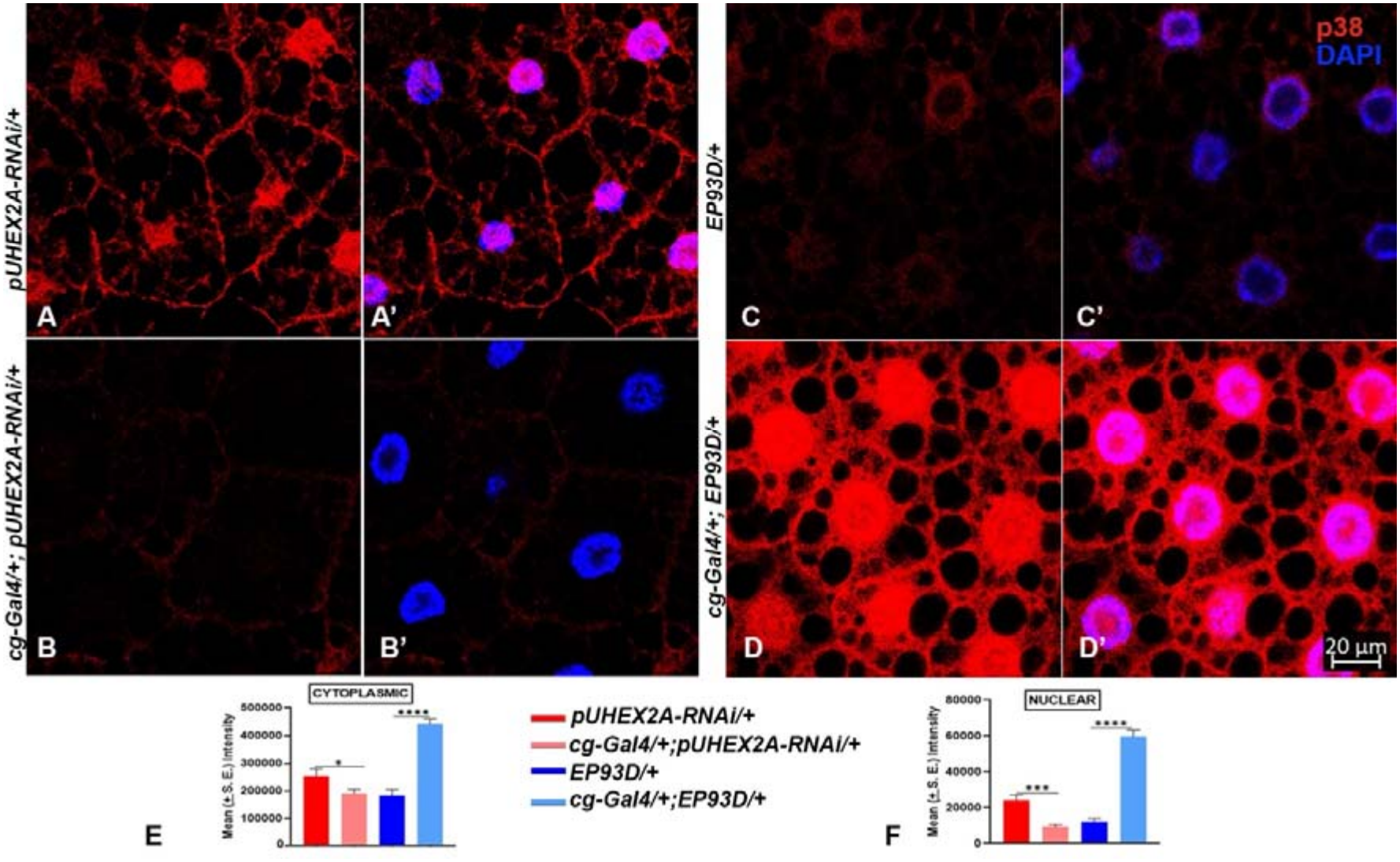
p38 levels in fat body cells change in proportion to the levels of *hsrω* transcripts. **A-D’.** Confocal projection images of Fat body immunostained for p38. Genotypes are noted on left of each column. Scale bar in D’ represents 20μm and applies to all images. **E-F** Histograms showing mean cytoplasmic (**E**) and nuclear (**F**) p38 signal intensities (Y-axis) in different genotypes (X-axis); genotype color codes shown between **E** and **F**.

### 3.3. *E.coli* infection in globally *hsrω* down-regulated condition affects locomotor activity of flies

We checked if the global down-regulation of AMPs in *Act-Gal4>exon-RNAi* impacts the flies’ response to *E. coli* infection. Survival of young flies of different genotypes following *E. coli* infection remained comparable with those in the corresponding un-infected flies (data not presented). Interestingly, however, it was noted that the *E*.*coli* infected *Act-Gal4*>*exon-RNAi* flies showed significant locomotor defects since they could hardly fly or climb up (Fig. S2A) although the infected *Act-Gal4*>*EP93D* flies did not show any change in their locomotion or climbing ability (Fig. S2B). The *cg-Gal4* driven e*xon-RNAi* or *EP93D* flies also did not show any locomotory or other effects following infection with *E*.*coli* (data not presented). Therefore, we checked levels of AMPs in whole larvae with *cg-Gal4* driven down- or up-regulation of *hsrω* transcripts in fat body. Interestingly, levels of none of the four AMPs were affected in whole larvae (Supplementary Fig. S2C, D). This suggests an inter-organ communication that compensates the reduced or elevated levels of AMPs in fat body so that the total AMP levels remain unaltered.

## 4. Discussion

Our results show for the first time that the *hsrω* lncRNAs positively regulate the AMP-dependent innate immune response in fat body of *Drosophila melanogaster* via multiple signalling pathways since activities of the tested AMP genes and levels of some of the key regulatory members of different signalling pathways in fat body, the major source of AMP production [6, 14], were positively correlated with levels of these transcripts.

We note that the nuclear levels of proteins like Relish, pJNK, dFOXO and p38 varied between the two control sets of larval fat bodies that carried either undriven *exon-RNAi* transgene or the undriven *EP93D* mutant allele. We found pJNK, dFOXO and p38 to be higher in nuclei of *EP93D/+* than in *exon-RNAi/+* control (undriven) fat body cells while nuclear Relish was less in *EP93D/+* than in *exon-RNAi/+*. Reasons for such variations are not clear but may be due to subtle uncharacterized genetic and/or developmental factors between the two sets of larvae. The significant point, however, is that the pairwise comparisons between age-matched un-driven and driven *exon-RNAi* or *EP93D* consistently showed correlated down- or up-regulation of all the examined proteins, except dFOXO.

Tak1 is a key kinase in the Imd pathway that activates the Relish transcription factor, and the JNK-signalling [2, 6, 28]. The observed reduced and elevated levels of Tak1 in *cg>exon-RNAi* and *cg>EP93D* expressing fat bodies, respectively, are in agreement with comparable changes in Tak1 levels in eye discs as reported earlier [9]. Changes in Tak1 levels appear to be related to the disruption of hnRNP dynamics that follow when levels of *hsrω*-nuclear transcripts are reduced or elevated [9-11]. Binding of hnRNP-K to the 3’UTR of Tak1 mRNA in mammalian cells inhibits its translation [31]. In view of the high conservation of both these proteins, we speculate that such post-transcriptional regulation of Tak1 by hnRNP-K (also known as Hrb57A or Bancal in *Drosophila*) may occur in fly cells as well since hnRNP-K/Hrb57F is associated with *hsrω*-dependent omega speckles [10] and down- or up-regulation of *hsrω* transcripts leads to its enhanced cytoplasmic or nuclear accumulation, respectively [9]. Therefore, it appears likely that the elevated cytoplasmic hnRNP-K/Hrb57F levels in *cg>exon-RNAi* expressing fat body cells may inhibit Tak1 mRNA translation by its enhanced binding at its 3’-UTR and thus result in the observed reduced levels of Tak1 protein. On the other hand, when this hnRNP gets accumulated in nucleus following over-expression of *hsrω* [9-11], Tak1 mRNA, freed of the hnRNP-K binding, would be more efficiently translated, leading to its elevated levels as observed here.

Our finding that levels of Relish were substantially reduced and elevated, respectively, in *cg>exon-RNAi* and *cg>EP93D* fat body cells agrees with the known positive regulation of Relish by Tak1 in the immune signalling [6, 28, 32].

The JNK signalling for AMP production in *Drosophila* is triggered independently by activated Tak1 and the TNF ligand Eiger [6, 28]. Both these pathways for JNK activation in *Drosophila* are suppressed or enhanced by down- or up-regulation of *hsrω* transcripts in eye discs [9]. In agreement, we found the pJNK levels to be similarly affected by *hsrω* transcript levels in fat body. In the AMP signalling, the phosphorylated JNK induces AMP expression by two distinct paths: in one, it promotes nuclear translocation of dFOXO and AP1 transcription factors which independently induce expression of AMPs [28] and in the other, pJNK in association with p38 activates the UPD cytokine, a member of the JAK-STAT pathway, leading to activation of AMPs like Drosomycin [5, 27, 32]. Our results suggest that while the pJNK-dFOXO pathway for AMP activation may not be affected by *hsrω* transcripts since the nuclear content of dFOXO was not significantly altered by changes in these transcripts, the pJNK-JAK/STAT branch appears to be influenced by *hsrω* transcripts since the nuclear p38 levels varied directly in proportion to the levels of *hsrω* transcripts.

It is notable that we found reduction or elevation in levels of *Drosomycin* transcripts following under- or over-expression, respectively, of *hsrω* lncRNAs to be much greater than any other AMPs examined by us (Fig. 1). *Drosomycin* expression is majorly regulated by Toll and JAK/STAT signalling [2, 5, 6, 27]. Dif and Dorsal transcription factors are the major transducers of Toll signalling for AMP production. Relish, a member of the same transcription factor family as Dorsal and Dif, is canonically considered to work through the Imd pathway [6, 24, 33]. However, Relish can also activate the Toll pathway dependent AMP genes like *Drosomycin* by heterodimerisation with Dif [34]. The elevated Relish levels can thus activate *Drosomycin* transcription via theToll pathway as well. Such bridging of the multiple AMP-regulatory pathways may explain the observed maximal effects on levels of Drosomycin following changes in *hsrω* transcripts since this AMP is regulated by all the four main pathways regulating innate immunity.

The loss of locomotor ability only in *E*.*coli* infected *Act-Gal4>exon-RNAi* flies is intriguing. Since muscle metabolism and the immune response are interconnected [35, 36], it is possible that down-regulation of *hsrω* and consequent compromised immune response makes the energy metabolism in muscles more vulnerable to *E. coli* infection. Absence of an effect on locomotor activity of *E coli* infected flies, which, despite down-regulation of *hsrω* in the fat body (*cg-Gal4>exon-RNAi*), had normal AMP levels in whole body, also suggests that global compromise in AMP levels when combined with infection may affect neuro-muscular activity.

A recent study has also implicated *hsrω* lncRNAs in the *Keap1* and *dSTING* mediated innate immune response in *Drosophila* [37]. Sub-optimal or excess production of AMPs impact fly’s survival and life span [2, 24, 38, 39]. The altered AMP response found in the present study may thus also contribute to the known reduced fitness and life span of flies with under- or over-expression of *hsrω* lncRNAs [12].

Some lncRNAs have been identified in recent years to suppress or enhance the AMP response in *Drosophila*. The lncRNA-CR11538 decoys Relish away from AMP promoters [40] while the *lncRNA-CR33942* enhances binding of Relish to *Diptericin* and *Attacin* promoters [41]. Another bioinformatic study [42] identified an additional *lncRNA-CR46018* regulating AMPs expression, and some mi-RNAs that regulate these three lncRNAs. Compared to these lncRNAs that regulate AMP response through the Toll and Imd pathways, present study shows for the first time that the *hsrω* lncRNA gene positively impacts multiple signalling pathways (Toll, Imd, JNK, and JAK/STAT) that regulate innate immunity in *Drosophila melanogaster*, and thus expands the diversity of regulatory roles of this non-coding gene to include *Drosophila* innate immunity as well.

## Credit authorship contribution statement

**Anjali Muraleedharan**: Conceptualization, Methodology, Investigation, Data curation, Formal analysis, Visualization, Writing-Original draft

**Subhash C Lakhotia**: Conceptualization, Resources, Supervision, Project administration, Writing-review and editing, Funding acquisition

## Funding

This study was supported by grants from the Department of Biotechnology, Government of India, New Delhi (BT/PR32126/BRB/10/1775/2019) and the Science & Engineering Research Board, Govt. of India (SB/DF/009/2019) to SCL, and the Lady Tata Memorial Trust Fellowship to AM.

## Declaration of competing interest

The authors declare no competing interest.

## Acknowledgements

We thank Bloomington *Drosophila* Stock Centre for *Act-Gal4* and *cg-Gal4* fly stocks and DSHB for the Relish antibody.

## Notes

### Competing Interest Statement

The authors have declared no competing interest.

