## Supplementary Data for "*hsrω* lncRNA modulates humoral immunity in *Drosophila melanogaster* fat body via multiple signalling pathways"

**Supplementary Material**

**Table S1.** List of primers used for qRT-PCR

| Transcript | Primer pairs (F = Forward; R = Reverse) | Comments |
| --- | --- | --- |
| *RP49* | F- TTGAGAACGCAGGCGACCGT  R- CGTCTCCTCCAAGAAGCGCAAG |  |
| *hsrω* Exon 1 | F- TGCAAGCAGTAGCTACAACCA  R- TTTTCCAGGGGGTTTGCGTA | Amplification of all the 7 *hsrω* transcripts |
| *hsrω* RD | F- GCTTACCCACCTTTCTCACG  R- GGACTGAGGCGGCTCTATTT | Amplification of only the *hsrω* RD transcripts |
| *hsrω* Repeat | F- AATTCAAAATCGCGTCTCGT  R- TGATTGGGGTAATCGGGATA | Amplification of only the longer nuclear *hsrω* transcripts carrying the 280bp tandem repeats |
| *Cecropin* | F- TCAGTCGCTCAGACCTCACT  R-GATGGCCAGAATGAGAGCGA |  |
| *Attacin* | F- AAGCATCCTAATCGTGGCCC  R-CACTTTGAGTGTTTCCGGCG |  |
| *Diptericin* | F- CACCGCAGTACCCACTCAAT  R- AATCTCGTGGCGTCCATTGT |  |
| *Drosomycin* | F- AGTACTTGTTCGCCCTCTTCGCTG  R-CCTTGTATCTTCCGGACAGGCAGT |  |

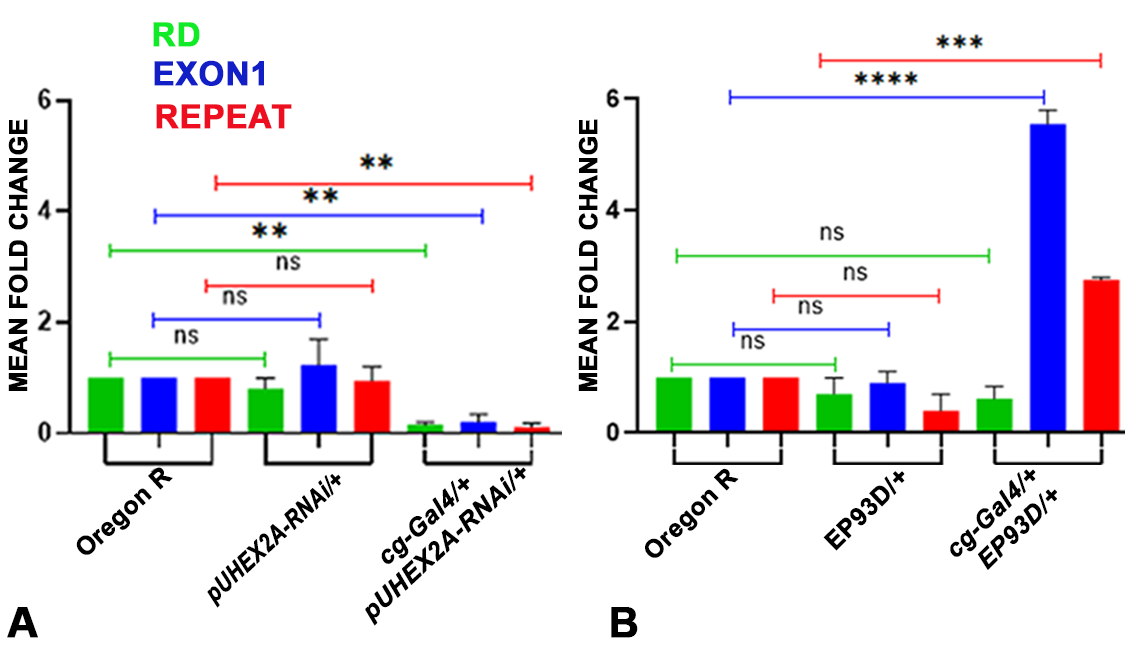

**Fig. S1.** Changes in levels of *hsrω* transcripts (Y axis) in larval fat bodies of different genotypes (X axis) with *cg-Gal4* driven down **(A)** or up-regulated **(B)** levels of *hsrω* transcripts; color codes for different *hsrω* transcripts on top in **A**.

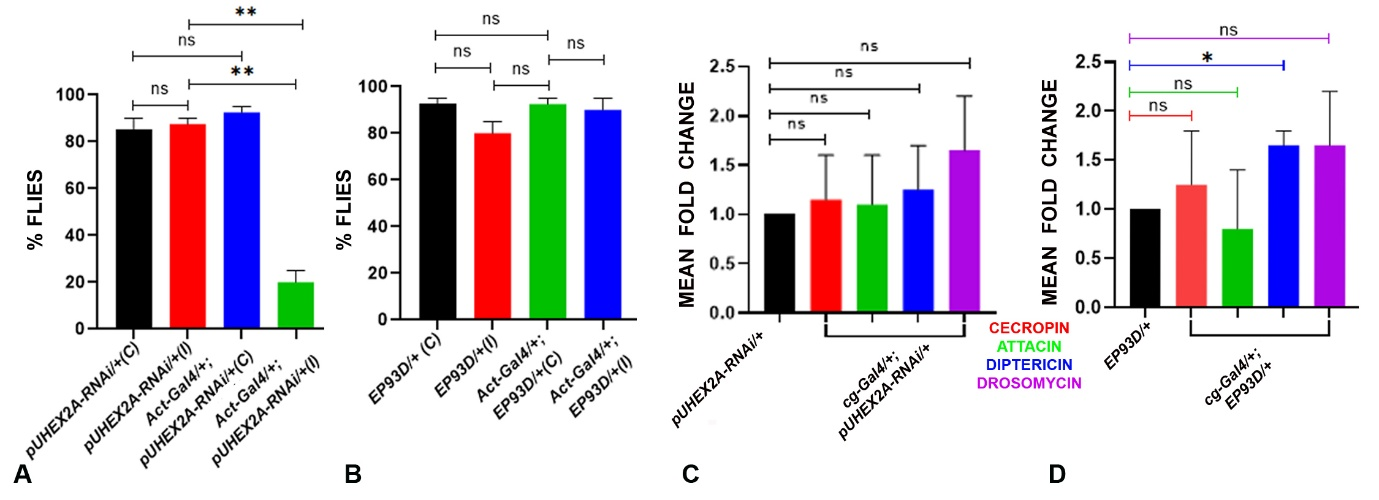

**Fig S2. A-B. Down-regulation of *hsrω* transcripts affects locomotor activities of *E.coli* infected flies** as revealed by **c**limbing assay: % flies that climbed up in 10sec on Y-axis and genotypes on X-axis (C and I indicate uninfected (control) and *E.coli* infected flies, respectively). **C-D. Changes in *hsrω* transcript levels only in fat body does not affect whole body AMP expression.** Changes in levels of AMP transcripts (Y axis) in whole larvae of different genotypes (X axis); AMP color codes between **C** and **D**.
